# The Adenosine Derivative IFC-305 Induces Transcriptomic Reprogramming and Attenuates Wnt/β-catenin Activity in HepG2 cells

**DOI:** 10.64898/2026.12.07.772012

**Authors:** Nuria Guerrero-Celis, Rebeca Pérez-Cabeza de Vaca, Carlos A. Peralta-Alvarez, Augusto C. Poot-Hernández, Félix Recillas-Targa, Jesús Rafael Rodríguez-Aguilera, Victoria Chagoya de Sánchez

## Abstract

Hepatocellular carcinoma (HCC) is characterized by aberrant activation of Wnt/β-catenin, which regulates cell proliferation, differentiation and migration, thereby contributing to tumor progression. IFC-305, an adenosine derivative previously investigated by our group for its antifibrotic and chemiopreventive anticancer effect in rats models of liver injury, has shown antiproliferative effects in these models, although its molecular targets remain poorly understood. The present study investigated the effects of IFC-305 on gene expression in HepG2. Transcriptomic analysis was performed by RNA-seq after 10 days of IFC-305 exposure, identifying 119 differentially expressed genes. IFC-305 treatment altered transcription programs related to glucose metabolism reducing gene expression of ALDOA, *ALDOB* and *LDHA*, as well reduced expression of HCC-associated biomarkers *AFP, GPC3* and *GLUL*. Inference of signaling pathway activity indicated increased activity in several pathways including Wnt. We further examined Wnt/β-catenin signaling and found that IFC-305 increased *NKD2* expression, a negative regulator of the signaling pathway, and reduced β-catenin transcriptional activity, cell number, migration and colony formation. In conclusion, IFC-305 induces transcriptomic changes associated with the attenuation of cellular processes linked to the malignant phenotype of HepG2 cells. This study provides new insights into the molecular effects of IFC-305 in liver cancer cells and supports further investigation into its potential as an antitumor treatment.

## Introduction

Liver cancer was the third leading cause of cancer-related deaths worldwide in 2024 in both men and women [1]. Hepatocellular carcinoma (HCC) represents the majority of primary liver cancers in adults [2, 3]. Its clinical management is complex by the frequent coexistence of cirrhosis that can limit therapeutic options [2, 4]. Patients diagnosed at advanced stages of disease are often not eligible for curative surgery [5, 6]. Systemic treatments, including sorafenib and combination of atezolizumab plus bevacizumab therapeutic drugs provide limited survival prospects for patients with unresectable HCC [7, 8]. Therefore, there is a critical need to continue studying new molecules with potential anticancer activity against liver cancer.

From the genomic perspective, advances in next-generation sequencing have enabled the identification of molecular signatures of HCC. These studies have highlighted the role of aberrant Wnt/β-catenin signaling in HCC development and progression [9, 10]. β-catenin plays a central role in both cell adhesion and the regulation of gene expression. At the plasma membrane β-catenin associates with cadherins and links them to the actin cytoskeleton through associated proteins, contributing to the maintenance of cell architecture and polarity [11]. In the context of the canonical Wnt signaling pathway, β-catenin acts as the main effector; when this pathway is activated, the protein is stabilized and accumulates in the cytoplasm, subsequently translocating to the nucleus, where it interacts with TCF/LEF transcription factors to induce the expression of genes involved in cell proliferation, differentiation, survival, and migration [12, 13].

Previously, our research group demonstrated the hepatoprotective effects of IFC-305, an adenosine derivative that prevents and reverses carbon tetrachloride (CCl4)-induced liver fibrosis in rats: IFC-305 exerts antifibrotic effects by reducing collagen accumulation through enhanced collagenase activity [14], repression of *Col1a1* expression via promoter DNA methylation, and induction of the collagen repressor PPARγ through remodeling of histone post-translational modifications (PTMs) at its promoter [15]. It also reduces the inflammatory process associated with cirrhosis [16, 17]. Furthermore, we demonstrated the chemopreventive effect of IFC-305 in a rat model of diethylnitrosamine (DEN)-induced progression from cirrhosis to HCC. In this model IFC-305 increased protein levels of the cell cycle inhibitor p27, decreased proliferating cell nuclear antigen (PCNA) protein levels, and reduced hepatocyte growth factor (*Hgf*) gene expression [18]. These findings suggest that IFC-305 has an antiproliferative effect in this experimental model. However, the molecular targets and mechanisms underlying these antiproliferative effects remain poorly understood. Therefore, further investigation is needed to elucidate the molecular pathways modulated by this adenosine derivative.

In the present study, we characterized the transcriptomic changes induced by IFC-305 in HepG2 cells and evaluated its effects on Wnt/β-catenin transcriptional activity, cell migration, and colony formation. This approach aimed to identify cellular processes responsive to IFC-305 and further characterize its effects in a human liver cancer cell model. We also highlight the potential of the IFC-305 as an adjuvant anticancer therapeutic strategy.

## Material and Methods

### Chemicals

IFC-305 is the aspartate salt of adenosine prepared with adenosine free base (MP Biomedicals, LLC, Illkirch, France) and L-aspartic acid (MP Biomedicals, Inc, Eschwege, Germany) as described in Patent no. MX220780; US 8,507,459 B2. The dye sulforhodamine B sodium salt was obtained from Sigma–Aldrich ® (S1402).

### Cell culture and Treatment

The human liver cancer cell line HepG2, was obtained from American Type Culture Collection (ATCC® HB-8065™ Lot. 63176294) and cultured with Eagle’s Minimum Essential Medium (ATCC® 30-2003 EMEM) supplemented with 10% fetal bovine serum (ATCC® SCRR-30-2020™) and penicillin streptomycin 1x (Gibco 15070063). The human hepatic progenitor HepaRG cells (Biopredic) was differentiated into hepatocyte-like cells for a 30 days, cultured with William’s medium (Gibco 12551-032) supplemented with 5 μg/mL insulin (Sigma I9278), 3x10^-5^ mM hydrocortisone (Sigma h0888) as well 10% fetal bovine serum (ATCC® SCRR-30-2020™) and penicillin streptomycin 1x (Gibco 15070063), media was replaced every 3 day.

Two experimental groups were defined: untreated cells as a control group and cells exposed to IFC-305. Both HepG2 and HepaRG cells were exposed to IFC-305 for 48 h for the evaluation of cellular cytotoxicity. In subsequent assays, only HepG2 was used, exposed to IFC-305 for 48 h for transfection, migration assay, on the other hand for the transcriptome analysis they were exposed to IFC-305 for 10 days.

### Cellular Cytotoxicity assay

For cellular cytotoxicity evaluation HepG2 cells were seeded into a 96-well plate (Corning ® no.3599) at a density of 1x10^4^ cells per well 24 h before treatment. Separately, HepaRG cells were seeded into a 96-well plate at 100% confluence and differentiated for 30 days prior to the assay. Then, cells were cultured with IFC-305 at different concentrations (0, 0.010, 0.100, 0.5, 1, 5 mM) for 48 h and cell density was evaluated by sulforhodamine B (SRB) assay [19, 20]. Briefly, cells were fixed with 10% (wt/vol) trichloroacetic acid and stained with SRB dye (Sigma–Aldrich ® S1402) in a 0.04% solution in acetic acid for 60 min. Then, the wells were rinsed with 1% acetic acid to remove unbound dye. The protein-bound dye was dissolved in 10 mM Tris-base solution (pH 10.5) and the absorbance was measured using a microplate reader (Biotek Cytation 3).

Cell survival was normalized to the untreated control, which was set as 100%. The half-maximal inhibitory concentration (IC50) in HepG2 cells was determined by nonlinear regression analysis of the concentration response, using Graph Pad Prism 8.0.2 (Graph Pad Software, Inc., La Jolla CA).

### TOP/FOPflash reporter assay

Luciferase reporter gene assay was performed to measure β-catenin transcriptional activity. High-performance lipofectamine 3000 was used following the manufacturer’s instructions (invitrogen, cat L3000-001, Carlsbad, CA 92008 USA). The cells were seeded in 12-well plates at a density of 1x10^**5**^ cells per well. The cells were placed in serum-free medium and co-transfected with 1 μg of the reporter (TOPFlash) or control reporter (FOPFlash) with

0.5 μg of plasmid renilla (Upstate cat. 21-170). Then, they were treated with 1 mM IFC-305 for 48 h. The reporter activity in the cell lysates was measured 48 h after transfection with the Dual-Luciferase Assay kit (Promega, Madison, WI, USA). The activity units were normalized to Renilla luciferase activity.

### Wound healing assay

Cells were seeded in a 35 mm petri dish to confluence 24 h before the assay, then pre-treated with [2.5 μg/mL] mitomycin C (Roche cat 10107409001) in serum-free medium and incubated at 37°C for 2 h. Next, a scratch was produced using a sterile pipette tip and washed with PBS. They were treated with 1 mM IFC-305 or without for control for 48 h. Photographs were acquired at 0 and 48 h after scratching the cell monolayer. Using the image J-win64 (FIJI) software package, ROI of the wound was measured to subsequently calculate the percentage wound closure [21].

### Colony formation assay

The clonogenic capacity of HepG2 cells was evaluated using *in vitro* colony formation assay [22]. Briefly, cells were seeded into a 6-well plate at a density of 2x10^4^ cells per well, 24 h before treatment. Subsequently, cells were cultured with 1 mM IFC-305 or without for 12 days and media was replaced every 3 days. Then, cells were fixed with 4% paraformaldehyde for 20 min and stained with 0.15% crystal violet for 10 min, removed the dye and washed several carefully times. The 6-well plate was dried at room temperature and images were acquired with a stereomicroscope ZEISS Axio zoom v.16. The colonies were analyzed using the image J-win64 (FIJI) software package.

### RNA extraction and Sequencing

HepG2 cells were seeded into a 100 mm petri dish (Corning® no. 430164) 3x10^**6**^ cells 24 h before treatment, were exposed to 1 mM IFC-305 or a control group without IFC-305 during 10 days, then RNA was isolated TRIzol (Invitrogen® 15596018) and treated with DNAse (Invitrogen 18068-015). RNA Library was prepared using NEBNext® Ultra™ RNA Library Prep Kit for Illumina® (rRNA depletion workflow using Illumina RiboZero) and Illumina TruSeq Small RNA Library Prep followed by sequencing using Illumina Hiseq technology. Assays were performed in three independent cell cultures for each condition.

### RNA-seq Data Processing

A quality evaluation was performed on all fastq files, using FastQC (v0.12.1) [23], then low quality reads were trimmed and sequencing adapters were removed with Trim Galore (v0.6.10) [24]. The pre-processed RNA-seq and small-RNA-seq were aligned against the human reference genome GRCh38 from Emsembl using HISAT2 (v2.2.3) [25] and Bowtie (v1.3.1) [26], respectively.

### Differential Expression Analysis

Gene-level abundance of raw reads was estimated for all samples with FeatureCounts (v2.0.6), then differential expression analysis was conducted using DESeq2 (v1.38.0) [27] within an R (v4.2.3) environment. For mRNA, counts were normalized using sample-specific size factors and differentially expressed genes (DEGs) were identified with a threshold of adjusted p-value <0.05 and absolute log2 foldchange >1. Meanwhile, small-RNA quantification was performed using miRBase (v23) annotations [28], specifically human mature miRNA sequences (hsa.gff3). Subsequently, a minimum expression filter was applied retaining those miRNAs that showed ≥ 10 counts across samples, miRNA expression data were normalized using DESeq2. Differentially expressed miRNAs (DEMs) were defined using an adjusted p-value <0.05 and log2 foldchange ≥0.58

### Gen Set Enrichment Analysis

Gen set enrichment analysis (GSEA) was performed using *clusterProfiler* R package (version 4.18.4). Genes were ordered according to DESeq2 Wald statistics, and the analysis was performed integrating information from 2 sources: Gene Ontology (GO) Biological Process and WikiPathways. Gene sets containing between 10 and 500 genes were considered, statistical significance was assessed based on Benjamini-Hochberg method, and gene sets with an adjusted p-values were considered significantly enriched. The normalized enrichment score (NES) was used to assess the magnitude and direction of gene set enrichment.

### Pathway Activity Inference

Pathway activity inference was performed using the PROGENy R package (v.1.32.0) [29]. The DESeq2-normalized counts matrix was log2-transformed after adding a pseudocount of 1 (log2 [normalized count +1]) used as input for the analysis. PROGENy was used to infer the activity of 14 signaling pathways using the 100 most informative footprint genes per pathway (top = 100) and. Differences between the control and IFC-305 groups were evaluated using an unpaired two-sided Welch’s t-test.

### Quantitative RT-qPCR

cDNA synthesis was performed with 2 μg of total RNA using reverse transcriptase and random primers. The qPCR was performed on StepOnePlus equipment from Applied Biosystems. All quantitative qPCR assays were performed independently in 3 cell cultures per condition in duplicate, using Maxima SYBR Green qPCR Master Mix (Thermo Fisher Scientific, Waltham, MA, US). Primers are indicated in Supplementary Table S1. Normalization was performed against control cells, using *SFRS4* as a housekeeping gene. RT-qPCR data were analyzed by the ΔΔCt method [30].

### Statistical analysis

The curve, dot plots and bar charts were generated using Graph Pad Prism 8.0.2 (Graph Pad Software, Inc., La Jolla CA) for Windows. “T” test were used for unpaired analyses comparing average between conditions, using Standard Error of Mean (SEM), p-values <0.05 were considered statistically significant.

### Figures

The figures were assembled using BioRender [31].

## Results

### IFC-305 Exhibits Selective Cytotoxicity in Liver Cancer Cells While Sparing Hepatocyte-like cells

First, we evaluated the cytotoxic effect of IFC-305 using sulforhodamine B assay to estimate cell survival [20]. HepG2 and HepaRG differentiated into hepatocyte-like cells were exposed to increasing concentrations of IFC-305 for 48 h, untreated cells were used as controls. Concentration-response curves were generated based on SRB staining. In HepG2 cells, IFC-305 induced a concentration-dependent reduction in cellular density; with significant decrease at 1 mM and 5 mM compared with the untreated control (p < 0.0001), with an IC50 of 1.58 mM **(Suppl. Fig. 1)**. In contrast, differentiated HepaRG cells showed no significant reduction in cell density, which remained close to 100% of the untreated control across IFC-305 concentrations tested. Based on these results, 1mM IFC-305 was selected for subsequent assays in HepG2 cells, as a cellular density at his concentration was approximately 60% of that in untreated controls after 48 h, allowing subsequent molecular and functional analyses.

### Sustained IFC-305 Treatment Alters the Transcriptomic Programs Related to the Cell-Cycle and Metabolism of HepG2 cells

Next, we asked whether the IFC-305 could affect gene expression in HepG2 cells. Therefore, HepG2 were treated with 1 mM IFC-305 for 10 days before RNA sequencing **(Figure 1A)**. This treatment period was selected to investigate stable transcriptomic changes associated with exposure to IFC-305, rather than transient responses. The overall transcriptomic impact of IFC-305 treatment was visualized using a volcano plot, showing the magnitude and statistical significance of gene expression changes according to the threshold adjusted *p-value* <0.05 and log2FC >1 **(Figure 1B)**. Comparison of IFC-305-treated cells with untreated controls identified 119 DEGs. In such context, 48 genes were upregulated and 71 were downregulated (Supplementary Table S2). The heatmap of DEGs expression showed that genes are clustered according to treatment condition **(Figure 1C)**.

**Figure 1.**
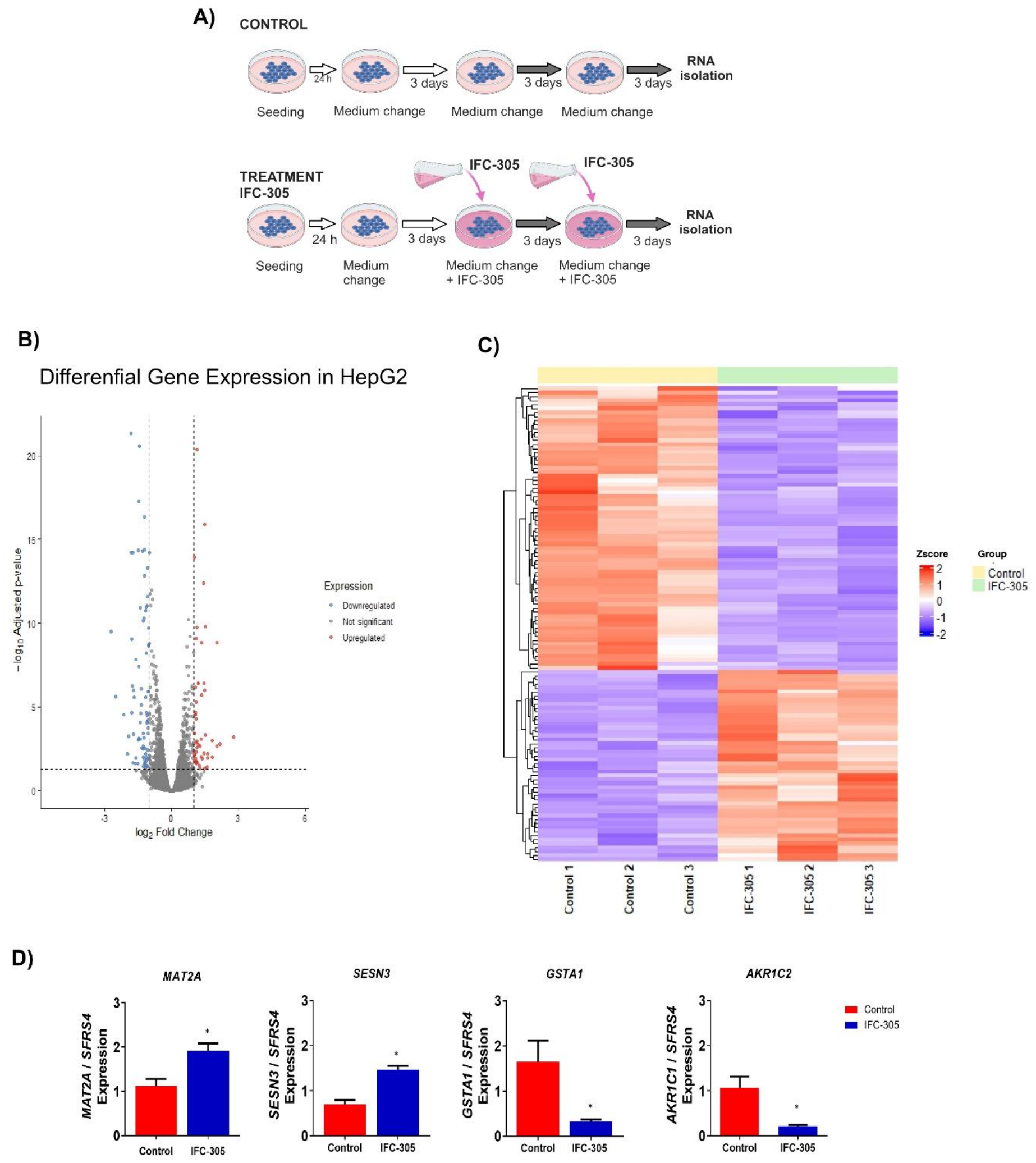
Differential expression of genes in HepG2 by the effect of IFC-305. A) Experimental model of HepG2 treatment with IFC-305. B) Distribution of gene expression changes. C) Heatmap represents differentially expressed genes (DEGs) with Wald test HM. E) Validation of DEGs, gene expression levels by RT-qPCR,. Data are presented as the mean ± SEM (standard error of mean) of three independent cultures. *Statistical difference (p < 0.05) vs control.

We validate selected gene expression changes, in particular we determined the expression levels of two upregulated *(MAT2A* and *SESN3)* and two downregulated (*GSTA1* and *AKR1C2*) genes by RT-qPCR **(Figure 1D)**. All four genes showed significant expression changes relative to untreated controls, and consistent with the levels observed by RNA-seq *(p*<0.05).

The gene set enrichment analysis (GSEA) revealed differential enrichment of multiple biological processes in HepG2 cells exposed to IFC-305. Among GO-Biological Process terms, positively enriched gene sets (red) were mainly associated with chromosome segregation, mitotic nuclear division and cell-cycle checkpoint signaling. In contrast, negatively enriched gene sets (blue) were related to cytoplasmic translation and metabolic processes, including amino acid metabolism, monocarboxylic acid metabolism and carboxylic acid catabolism. Similarly, analysis using WikiPathways database revealed positive enrichment of gene sets related to the senescence-associated secretory phenotype, the cell cycle, and VEGFA/VEGFR2 signaling, whereas gene sets related to glycolysis and gluconeogenesis, amino acid metabolism, and PPAR signaling showed negative enrichment **(Figure 2A)**. Together, these results show that treatment of HepG2 cells with the adenosine derivative IFC-305 alters gene transcription programs related to cell-cycle and cell metabolism.

**Figure 2.**
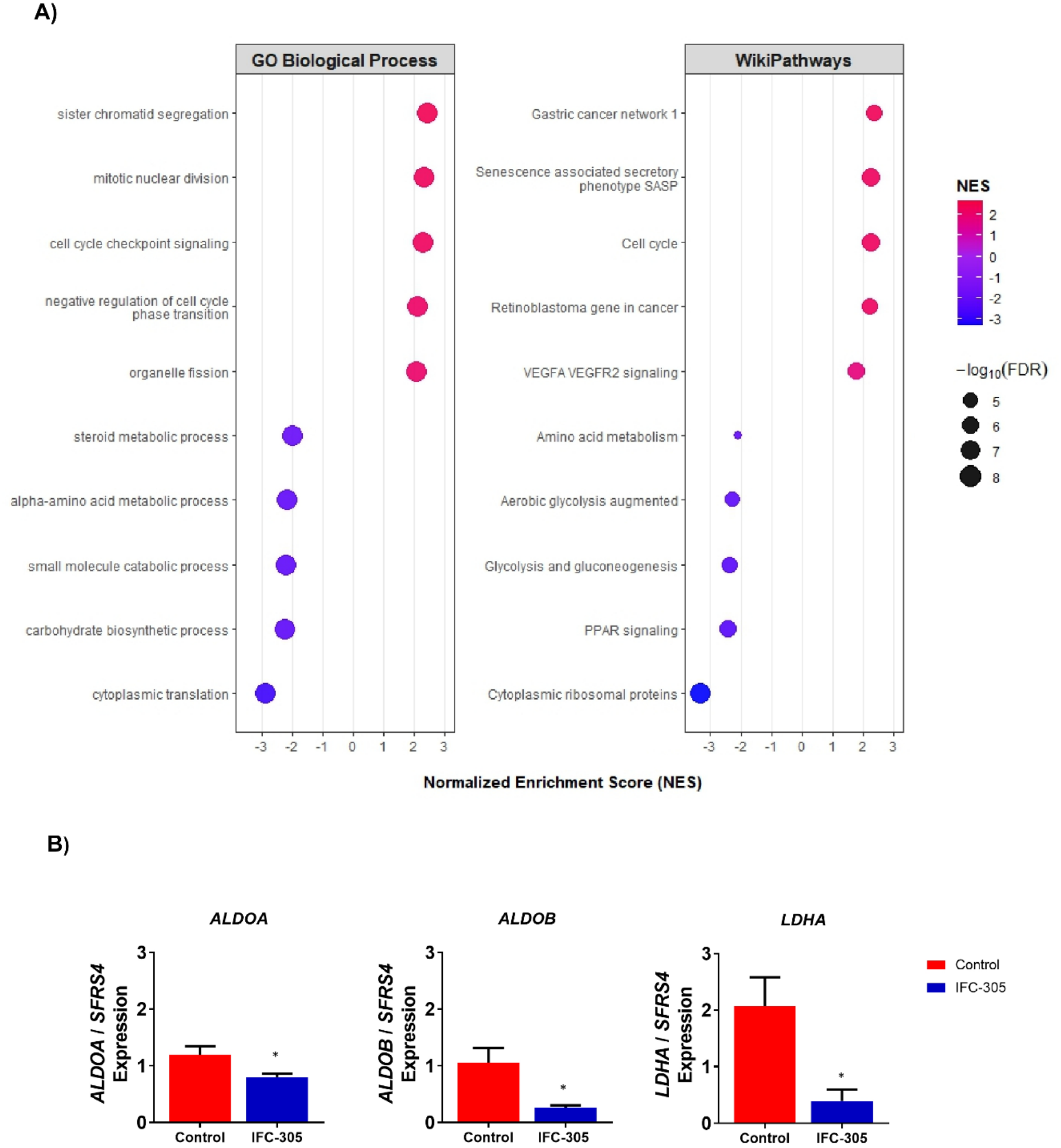
Gen Set Enrichment Analysis (GSEA) of transcriptomic changes induced by IFC-305 in HepG2 cells. A) GSEA in terms of Gen Ontology Biological Process and WikiPathways database. The normalized enrichment score (NES) with positive values indicating enrichment among genes upregulated by IFC-305, and negative values indicating enrichment among genes downregulated. Dot size represents –log10-transformed false discovery rate (FDR). B) Evaluation of genes involved glucose *ALDOA, ALDOB* and *GLUL* gene expression levels by RT-qPCR. Data are presented as the mean ± SEM (standard error of mean) of three independent cultures. *Statistical difference compared with control (p < 0.05).

### IFC-305 Changes the Expression of Glucose Metabolism Genes, HCC Biomarkers and miRNA Profile

Based on the observed changes in genes related to cell metabolism, we asked whether glucose metabolism genes exhibited a different expression pattern. Then and consistent with the negative enrichment of metabolic pathways, the expression of *ALDOA, ALDOB* and *LDHA*, genes involved in glucose metabolism, was evaluated by RT-qPCR. The expression of all three genes analyzed was significantly reduced in IFC-305 treated cells compared with untreated controls (*p*<0.05) **(Figure 2B)**. These results show that exposure to 1 mM IFC-305 reduces the expression of genes involved in glucose metabolism. *ALDOA* and *ALDOB* encode aldolase isoenzymes, that catalyze the reversible conversion of fructose-1,-6-biphosphate into dihydroxyacetone phosphate (DHAP) and glyceraldehyde-3-phosphate (G3P), a key step during glycolysis [32], whereas *LDHA* encodes the lactate dehydrogenase A chain, its a subunit of tetrameric enzyme lactate dehydrogenase, a cytosolic enzyme that catalyzes the conversion of pyruvate to lactate, a reaction associated with anaerobic glycolysis [33].

Beyond the changes in the expression of metabolism related genes, we examined the RNA-seq dataset for changes in the expression of genes associated with HCC. Specifically, we evaluated alpha-fetoprotein (*AFP*), glypican-3 (*GPC3*) and glutamine synthetase (*GLUL*) genes which are widely used as biomarkers for determining the stage of HCC [34]. The dot plots showed a lower mean for DESeq2-normalized counts for *AFP, GPC3*, and *GLUL* in IFC-305 treated cells than in untreated controls (**Suppl. Fig. 2)**.

In addition to changes in mRNA, the effect of IFC-305 treatment on miRNA expression was evaluated. A total of 33 miRNAs were identified, of which 18 were upregulated and 15 were downregulated. The expression patterns of these miRNAs were visualized in a heatmap for miRNAs **(Suppl. Fig. 3A)** while their fold change and statistical significance were displayed in a volcano plot **(Suppl. Fig. 3B)**.

These findings indicate that IFC-305 reduces the expression of genes involved in glucose metabolism (*ALDOA, ALDOB* and *LDHA)* and HCC-associated biomarkers (*AFP, GPC3* and *GLUL*) in HepG2 cells. Moreover, alterations in the miRNA expression profile were identified.

### IFC-305 Increases Wnt Signaling Pathway Activity and Reduces β-catenin Transcriptional Activity

We sought to determine whether the changes in gene expression induced by IFC-305 affected the activity of certain signaling pathways. Therefore, signaling pathway activity inference was performed using PROGENy, a tool that uses gene signatures responsive to experimental perturbations. The analysis indicated negative inferred activity scores (blue) for VEGF, p53, TRAIL, JAK-STAT, estrogen and hypoxia. In contrast, positive inferred activity scores (red) were observed EGFR, NF-κB, Wnt, TNF-α, TGF-β and MAPK signaling in HepG2 cells treated with IFC-305 compared with untreated controls. The color intensity reflects the magnitude of pathway activity **(Figure 3A)**. These results showed that hypoxia signaling exhibited the largest decrease in inferred activity, whereas MAPK showed the highest positive activity following IFC-305 treatment. However, we focused on the β-catenin-dependent Wnt signaling, which is a key oncogenic driver involved in HCC development and progression.

**Figure 3.**
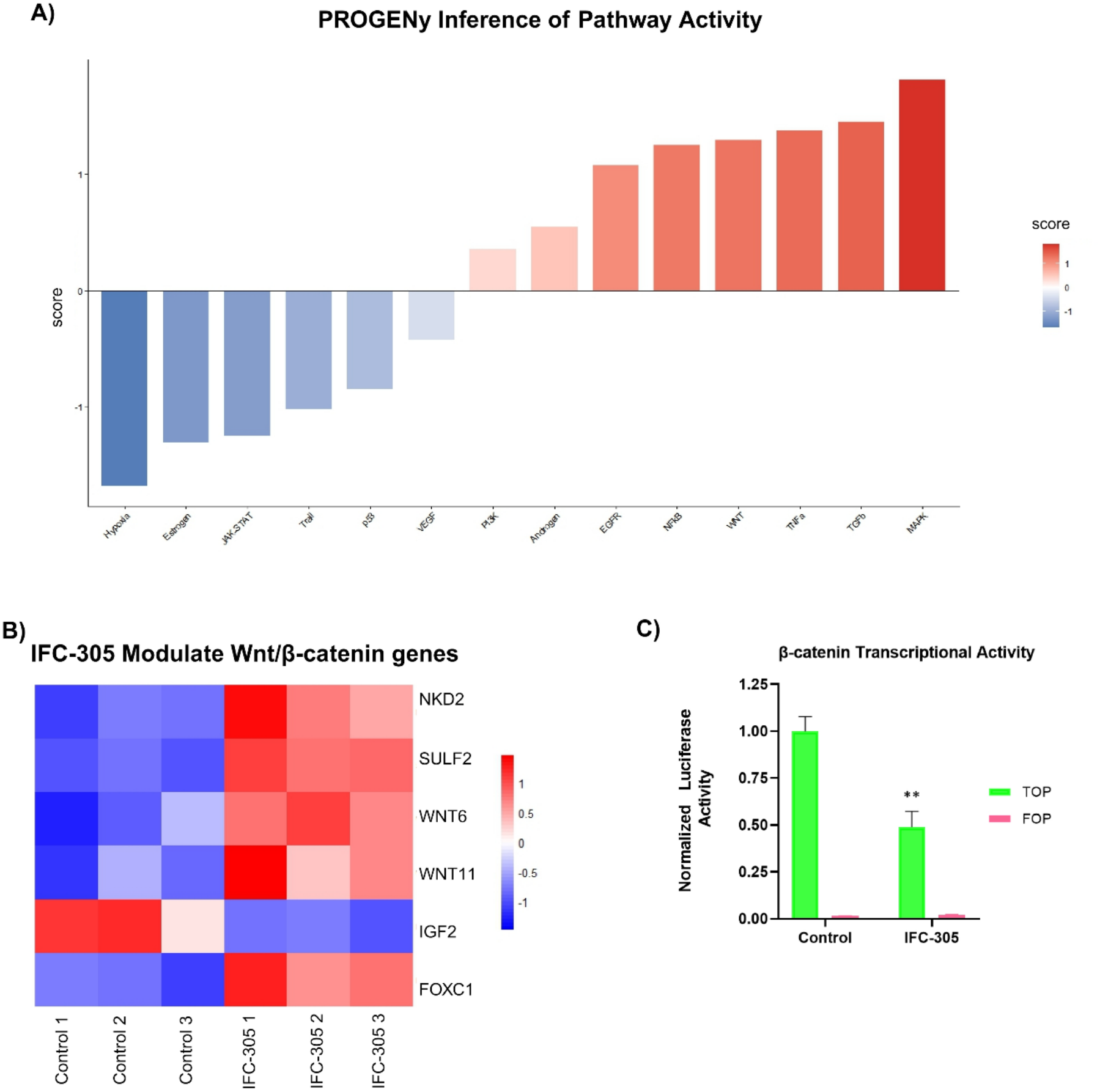
β-catenin Transcriptional Activity. A) Heatmap show differential expression of genes involved in the Wnt/ β-catenin signaling in HepG2 cells treated with IFC-305 compared with untreated control. B) β-catenin Transcriptional Activity using TOP/FOPFlash reporter system, HepG2 cells exposure IFC-305 for 48 h. Luciferase was normalized with Renilla. Data data are presented as the mean ± SEM (standard error of mean) of three independent cultures. **Statistical difference compared with control (p < 0.001).

Following the identification of transcriptomic alterations induced by sustained exposure to IFC-305, we sought to determine the impact of the treatment on Wnt/β-catenin signaling.Examination of DEGs associated with Wnt/β-catenin signaling identified *NKD2, WNT6, WNT11, SULF2, FOXC1, KLF5 and MMP2* genes. Among these genes, *NKD2, which* encodes a negative regulator of the pathway, was upregulated following IFC-305 treatment compared with the untreated control (**Figure 3B)**.

The effect of IFC-305 on the Wnt/β-catenin pathway was evaluated by measuring β-catenin/TCF-LEF-dependent transcriptional activity using the TOPFlash/FOPFlash reporter system. The TOPFlash reporter contains multiple TCF/LEF transcription factor bindings sites upstream of the luciferase reporter gene, allowing the measurement of transcriptional activity driven by β-catenin/TCF/LEF complexes. In contrast, the FOPFlash reporter contains muted TCF/LEF binding sites and serves as a negative control for nonspecific reporter activity [35]. In HepG2 cells treated with 1 mM IFC-305 for 48 h, Renilla-normalized TOPFlash luciferase activity was significantly lower than in untreated controls (*p < 0*.*001*). FOPFlash luciferase activity remained low in both conditions **(Figure 3C)**.

### IFC-305 Reduces Wound Closure and Colony Formation in HepG2

Given the involvement of /β-catenin signaling in HCC progression, we further examined the effect of IFC-305 on cell migration and colony formation.The effect of IFC-305 on HepG2 cells migration was assessed using a wound-healing assay. Representative images were obtained at 0 and 48 h after scratching in untreated control and cultures treated with 1 mM IFC-305. Untreated cells showed partial wound closure at 48 h, whereas IFC-305 treated cultures retained a larger open wound area **(Figure 4A)**. Quantification of wound closure revealed a significant lower percentage of closure in IFC-305 treated cultures than in untreated controls (*p* < 0.001) **(Figure 4B)**.

**Figure 4.**
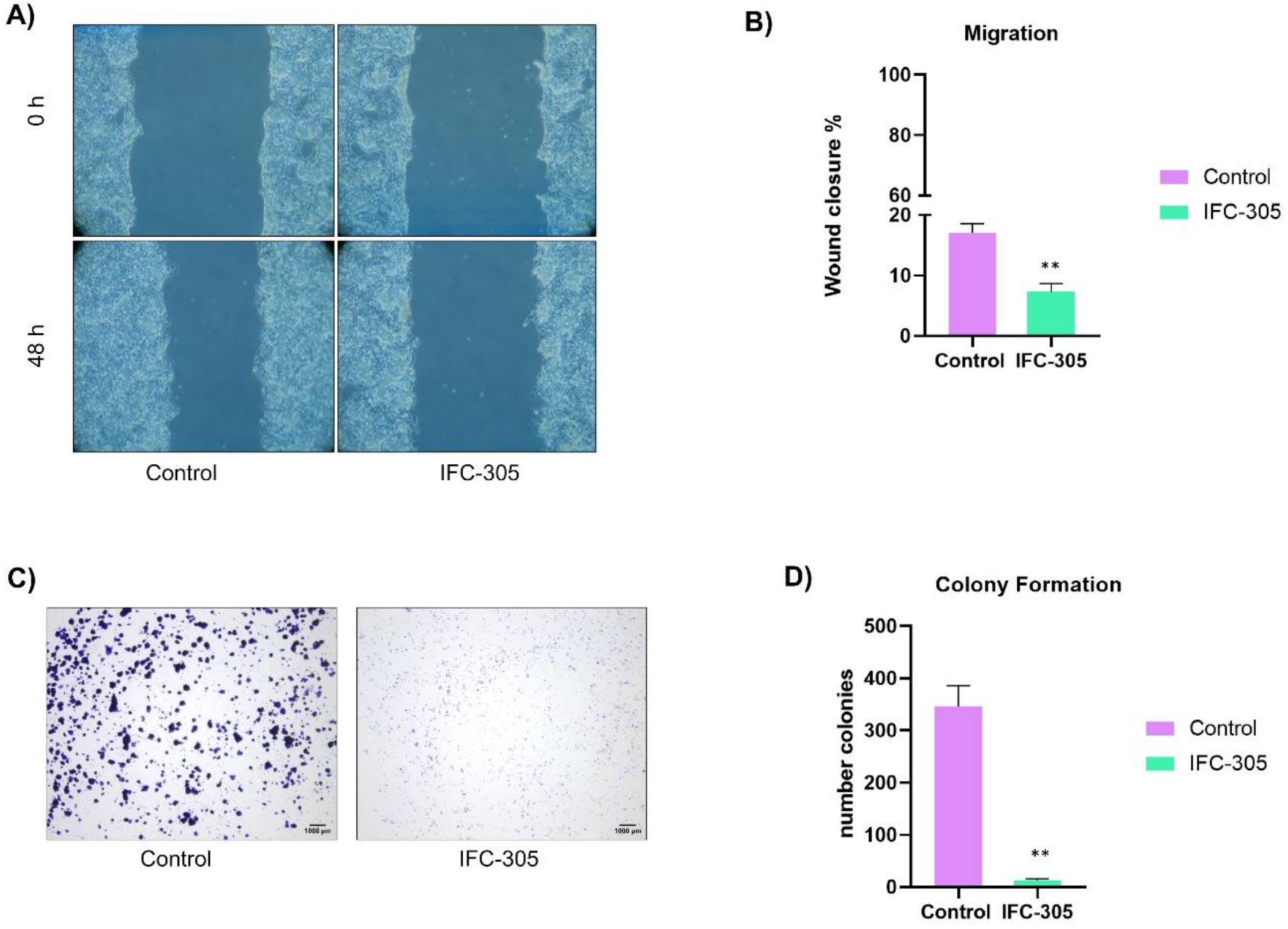
IFC-305 reduces migration and colony formation in HepG2 cells. A) Representative images at 0 and 48 h after wounding in untreated cells and IFC-305 treated cells. Images were acquired at 10x using Olympus CK2. B) Quantification of the percentage of wound closure. C) Representative images of colonies formed by untreated control and IFC-305 treated HepG2 cells, acquired at 20x using Olympus XI7. D) Quantification of colonies. Data are presented as the mean ± SEM (standard error of mean) of three independent cultures. **Statistical difference compared with control (p < 0.001).

In addition, the effect of IFC-305 on the clonogenic capacity of HepG2 cells was evaluated using a colony formation assay. Compared with untreated controls, exposure to 1 mM IFC-305 for 12-days reduced colony formation **(Figure 4C)**. Quantitative analysis confirmed that IFC-305-treated cultures formed significantly fewer colonies than controls (*p* < 0.001) **(Figure 4D)**.

## Discussion

In this study, we investigated the transcriptional impact of the adenosine derivative IFC-305 on HepG2 cells and identified changes in genes involved in multiple biological processes, including metabolism and cell-cycle regulation. We also examined changes in genes associated with Wnt/β-catenin signaling and evaluated β-catenin/TCF/LEF-dependent transcriptional activity, given the established relevance of this pathway in HCC.

To characterize the effects of IFC-305 *in vitro*, we first evaluated cytotoxic effects in HepG2 and HepaRG cells differentiated into hepatocyte-like cells. The SRB assay indicated differential cytotoxic response in the two hepatic cell models: IFC-305 reduced HepG2 cell survival, whereas no significant reduction was detected in differentialed HepaRG cells under the conditions tested **(Suppl. Fig 1)**. Adenosine, the main component of IFC-305, interacts with cells through four membrane receptors (A1, A2A, A2B and A3) and equilibrative and concentrative nucleoside transporters [36, 37]. Adenosine responses depend in part on concentration and cellular context, which may help explain the differential cytotoxic responses of the two models. However, the absence of a cytotoxic effect of IFC-305 in hepatocyte-like cells requires further in-depth study. On the other hand, the response observed in HepG2 cells complements previous findings from our group showing that IFC-305 reduced cell proliferation in a rat model of progression from cirrhosis to HCC [18].

GSEA indicated that prolonged IFC-305 treatment altered transcriptional programs associated with cell cycle regulation and metabolism in HepG2 cells **(Figure 2A)**. The negative enrichment of metabolism related gene sets suggests that changes in metabolic gene expression alterations are an important component of the response to IFC-305. In this context, the reduced expression of genes involved in glucose metabolism *ALDOA, ALDOB* and *LDHA*, is of particular interest, as increased aerobic glycolysis is a well-established feature of many cancer cells [38]. However, these expression changes do not establish whether IFC-305 reduces glycolytic flux. In addition, mean normalized RNA-seq counts for the HCC-associated genes *AFP, GPC3 and GLUL* were lower following IFC-305 treatment **(Suppl. Fig. 2)**. These descriptive differences suggest possible changes in HCC-associated gene expression, but do not establish a reduction in the malignant phenotype of HepG2 cells. In this regard, we evaluated the effects of IFC-305 treatment modifies on one of the main signaling pathways involved in HCC progression and their association with a reduction in the malignant phenotype of HepG2 cells.

PROGENy analysis provides a useful approach for inferring changes in signaling pathway activity in response to IFC-305 treatment. The analysis indicated a positive activity score for Wnt signaling, suggesting increased inferred pathway activity in IFC-305 treatment **(Figure 3A)**. Based on this result, we focused on examining the β-catenin-dependent Wnt pathway, which contributes to HCC progression through its roles in cell cycle, amino acid metabolism, cell adhesion, migration, and the maintenance of stem-like properties [10, 12, 39]. Activation of this pathway characterizes molecular subsets of HCC [3, 40], and has motivated the development of therapeutic strategies targeting Wnt/β-catenin signaling [41].

Given the role of β-catenin as a transcriptional effector of canonical Wnt signaling, we evaluated β-catenin/TCF/LEF-dependent transcriptional activity. The TOP/Flash reporter assay showed that IFC-305 significantly reduced β-catenin/TCF/LEF-dependent transcription activity in HepG2 cells **(Figure 3C)**. This result supports an effect on the transcriptional output of the pathway.

Additionally, *NKD2*, which encodes a negative regulator of Wnt/β-catenin signaling, was among the genes significantly upregulated following IFC-305 treatment NKD2 belongs to the Naked cuticle protein family and has been implicated in the negative regulation of Wnt/β-catenin signaling in HCC. *NKD2* belongs to the Naked cuticle protein family and has been implicated in the negative regulation of Wnt/β-catenin signaling in HCC [42]. Low Nkd2 levels have been reported in human HCC samples and are associated with poor clinical outcomes [43]. These data support that IFC-305 treatment may contribute to the attenuation of Wnt/β-catenin signaling activity. The increase in NKD2 expression raises the possibility that this regulator contributes to the response to IFC-305. However, its involvement in the reduction of reporter activity remains to be established, particularly because gene expression and reporter activity were evaluated after 10 days and 48 h of treatment, respectively.

The wound-healing assay revealed that IFC-305 reduces the migratory capacity after 48 h **(Figure 4A, B)**. Since cell proliferation was inhibited by mitomicin C pretreatment before to scratch, the reduced wound closure by IFC-305 reflects an alteration of cell migration resulting from IFC-305 exposure. This finding is particularly relevant, as cell migration is a key process involved in metastatic dissemination and tumor progression [44]. In addition, IFC-305 reduced colony formation during 12 days of treatment **(Figure 4C, D)** indicating a reduced capacity to establish and maintain clonal growth following sustained exposure [45]. Together, these findings suggest that IFC-305 may affect cellular properties relevant to HCC progression, including migration and cologenic growth.

## Conclusions

The present study demonstrates that adenosine derivative IFC-305 reduces cell number in HepG2, while no apparent cytotoxic effect was observed in HepaRG differentiated into hepatocyte-like cells. Regarding the molecular response, prolonged treatment with the adenosine derivative IFC-305 induces transcriptomic changes in HepG2 cells, affecting gene expression programs associated with amino acid and glucose metabolism and cell cycle regulation and process related to HCC progression. The reduced expression of *ALDOA, ALDOB* and *LDHA* further supports an effect on expression of metabolism related genes IFC-305 on glucose metabolism, while the decreased expression HCC associated markers including *AFP, GPC3* and *GLUL* suggest alterations in transcriptional features characteristic of the HepG2 phenotype.

IFC-305 also reduced β-catenin/TCF/LEF-dependent transcriptional activity. The upregulation of *NKD2*, which encodes a negative regulator of Wnt signaling, identifies a candidate contributor to this response, although its involvement remains to be established. Treatment also reduced wound closure and colony formation in HepG2 cells.

Together, these findings provide experimental support for the antitumor potential of IFC-305, linking transcriptomic changes with reduced β-catenin transcriptional activity, cell migration and colony formation, which are changes associated with the attenuation of the malignant phenotype of liver cancer cells. Future studies are needed to determine the mechanisms connecting these responses and assess whether the findings extend to additional experimental models.

## Abbreviations

HCC: hepatocellular carcinoma
CCl4: carbon tetrachloride
DEN: diethylnitrosamine
*Hgf*: hepatocyte growth factor
SRB: sulforhodamine B
RNA: ribonucleic acid
PCA: principal component analysis
DEGs: differentially expressed genes
DEMs: differentially expressed miRNAs
GSEA: gene set enrichment analysis
GO: gene ontology
*AFP*: alpha-fetoprotein
*GPC3*: glypican 3
*GLUL*: glutamine synthetase.

## Acknowledgments

The authors thank Biol. Georgina Guerrero-Avendaño from Departamento de Genética Molecular, Instituto de Fisiología Celular, UNAM, Dr. Valentin Mendoza-Martinez, Dr. Ruth Rincón-Heredia from Departamento de Biología Celular y Desarrollo, Instituto de Fisiología Celular, UNAM, Juan Manuel Barbosa Castillo and Ivett Rosas Arciniega from Unidad de Computo, Instituto de Fisiología Celular for their technical assistance. Dra. Martha Robles-Flores and Dra. Cristina Castañeda-Patlán from Departamento de Bioquímica, Facultad de Medicina, UNAM, for the donation of plasmids as well technical assistance. To Gabriela Valdés and Rosario Villaseñor for administrative help. The authors also thank Dr. Francisco Torres-Quiroz y al Dr. Adolfo Garcías-Sainz from Instituto de Fisiología Celular, UNAM, for their review of the manuscript. In addition, thank to the Miguel Alemán A. C. for the financial support and the Doctoral Program in Biomedical Sciences at UNAM (Programa de Doctorado en Ciencias Biomédicas de la Universidad Nacional Autónoma de México) No. 303175795.

## Author contributions

NGC and VCS conceptualized the project. NGC performed the great majority of experiments. JRRA prepared the samples for RNA-seq. CAPA and ACPH performed the bioinformatic analysis. FRT, JRRA and VCS supervised the project and provided guidance. RPCV, JRRA and VCS acquired funding for the project. NGC and JRRA wrote the paper. All authors read, edited and approved the manuscript.

## Data Available

The raw RNA-seq and miRNA-seq data have been deposited in the NCBI Gene Expression Omnibus (GEO) and are currently undergoing the accessioning process. The accession numbers and direct links will be made available upon publication. For inquiries regarding data access prior to publication, please contact the corresponding author, JRRA, at.

## Declarations

Competing Interests: The authors declare no conflict of interest. Ethical approval and consent to participate: Not applicable

## References

1. Sung H, Filho AM, Laversanne M, et al (2026) Global cancer statistics 2024: GLOBOCAN estimates of incidence and mortality worldwide for 34 cancers in 186 countries. CA Cancer J Clin 76:e70090. 10.3322/caac.70090

2. Villanueva A (2019) Hepatocellular Carcinoma. N Engl J Med 380:1450–1462. 10.1056/NEJMra1713263

3. Llovet JM, Kelley RK, Villanueva A, et al (2021) Hepatocellular carcinoma. Nat Rev Dis Primers 7:6. 10.1038/s41572-020-00240-3

4. Chagoya de Sánchez V, Chávez E, Velasco-Loyden G, et al (2018) Interaction of mitochondrial and epigenetic regulation in hepatocellular carcinoma. In: Liver Cancer. IntechOpen

5. European Association for the Study of the Liver (2019) Corrigendum to “EASL Clinical Practice Guidelines: Management of hepatocellular carcinoma” [J Hepatol 69 (2018) 182-236]. J Hepatol 70:817. 10.1016/j.jhep.2019.01.020

6. Reig M, Sanduzzi-Zamparelli M, Forner A, et al (2026) BCLC strategy for prognosis prediction and treatment recommendations: The 2026 update. J Hepatol 84:631–654. 10.1016/j.jhep.2025.10.020

7. Llovet JM, Ricci S, Mazzaferro V, et al (2008) Sorafenib in advanced hepatocellular carcinoma. N Engl J Med 359:378–390. 10.1056/NEJMoa0708857

8. Finn RS, Qin S, Ikeda M, et al (2020) Atezolizumab plus bevacizumab in unresectable hepatocellular carcinoma. N Engl J Med 382:1894–1905. 10.1056/NEJMoa1915745

9. Cancer Genome Atlas Research Network. Electronic address, Cancer Genome Atlas Research Network (2017) Comprehensive and integrative genomic characterization of hepatocellular carcinoma. Cell 169:1327–1341.e23. 10.1016/j.cell.2017.05.046

10. Aoki T, Nishida N, Kurebayashi Y, et al (2025) Molecular classification of hepatocellular carcinoma based on zoned metabolic feature and oncogenic signaling pathway. Clin Mol Hepatol 31:981–1002. 10.3350/cmh.2024.1088

11. Valenta T, Hausmann G, Basler K (2012) The many faces and functions of β-catenin. EMBO J 31:2714–2736. 10.1038/emboj.2012.150

12. Russell JO, Monga SP (2018) Wnt/β-catenin signaling in liver development, homeostasis, and pathobiology. Annu Rev Pathol 13:351–378. 10.1146/annurev-pathol-020117-044010

13. Clevers H, Nusse R (2012) Wnt/β-catenin signaling and disease. Cell 149:1192–1205. 10.1016/j.cell.2012.05.012

14. Pérez-Carreón JI, Martínez-Pérez L, Loredo ML, et al (2010) An adenosine derivative compound, IFC305, reverses fibrosis and alters gene expression in a pre-established CCl4-induced rat cirrhosis. The International Journal of Biochemistry & Cell Biology 42:287–296

15. Rodríguez-Aguilera JR, Guerrero-Hernández C, Pérez-Molina R, et al (2018) Epigenetic Effects of an Adenosine Derivative in a Wistar Rat Model of Liver Cirrhosis. J Cell Biochem 119:401–413. 10.1002/jcb.26192

16. Domínguez-López M, de Vaca RP-C, Rodríguez-Aguilera JR, et al (2023) Liver fibrotic development is reduced through inflammation prevention by an adenosine derivative compound. Biomed Pharmacother 165:115216. 10.1016/j.biopha.2023.115216

17. Pérez-Cabeza de Vaca R, Domínguez-López M, Guerrero-Celis N, et al (2018) Inflammation is regulated by the adenosine derivative molecule, IFC-305, during reversion of cirrhosis in a CCl4 rat model. Int Immunopharmacol 54:12–23. 10.1016/j.intimp.2017.10.019

18. Velasco-Loyden G, Pérez-Martínez L, Vidrio-Gómez S, et al (2017) Cancer chemoprevention by an adenosine derivative in a model of cirrhosis-hepatocellular carcinoma induced by diethylnitrosamine in rats. Tumor Biology 39:101042831769119

19. Voigt W (2005) Sulforhodamine B assay and chemosensitivity. Methods Mol Med 110:39–48. 10.1385/1-59259-869-2:039

20. Vichai V, Kirtikara K (2006) Sulforhodamine B colorimetric assay for cytotoxicity screening. Nat Protoc 1:1112–1116. 10.1038/nprot.2006.179

21. Grada A, Otero-Vinas M, Prieto-Castrillo F, et al (2017) Research Techniques Made Simple: Analysis of Collective Cell Migration Using the Wound Healing Assay. J Invest Dermatol 137:e11–e16. 10.1016/j.jid.2016.11.020

22. Franken NAP, Rodermond HM, Stap J, et al (2006) Clonogenic assay of cells in vitro. Nat Protoc 1:2315–2319. 10.1038/nprot.2006.339

23. Andrews S FastQC: A Quality Control tool for High Throughput Sequence Data. Babraham Bioinformatics

24. Krueger F, James F, Ewels P, et al (2023) FelixKrueger/TrimGalore: v0.6.10 - add default decompression path. Zenodo

25. Pertea M, Kim D, Pertea GM, et al (2016) Transcript-level expression analysis of RNA-seq experiments with HISAT, StringTie and Ballgown. Nat Protoc 11:1650–1667. 10.1038/nprot.2016.095

26. Langmead B, Trapnell C, Pop M, Salzberg SL (2009) Ultrafast and memory-efficient alignment of short DNA sequences to the human genome. Genome Biol 10:R25. 10.1186/gb-2009-10-3-r25

27. Love MI, Huber W, Anders S (2014) Moderated estimation of fold change and dispersion for RNA-seq data with DESeq2. Genome Biol 15.: 10.1186/s13059-014-0550-8

28. Kozomara A, Birgaoanu M, Griffiths-Jones S (2019) miRBase: from microRNA sequences to function. Nucleic Acids Res 47:D155–D162. 10.1093/nar/gky1141

29. Schubert M, Klinger B, Klünemann M, et al (2018) Perturbation-response genes reveal signaling footprints in cancer gene expression. Nat Commun 9:20. 10.1038/s41467-017-02391-6

30. Schmittgen TD, Livak KJ (2008) Analyzing real-time PCR data by the comparative C(T) method. Nat Protoc 3:1101–1108. 10.1038/nprot.2008.73

31. BioRender: Scientific Figure and Illustration Software. https://BioRender.com. Accessed 9 Nov 2026

32. David Nelson MC Lehninger principles of biochemistry, eighth edition. McMillan Learning

33. Valvona CJ, Fillmore HL, Nunn PB, Pilkington GJ (2016) The regulation and function of lactate dehydrogenase A: Therapeutic potential in brain tumor. Brain Pathol 26:3–17. 10.1111/bpa.12299

34. Dhanasekaran R, Suzuki H, Lemaitre L, et al (2025) Molecular and immune landscape of hepatocellular carcinoma to guide therapeutic decision-making. Hepatology 81:1038–1057. 10.1097/HEP.0000000000000513

35. Molenaar M, van de Wetering M, Oosterwegel M, et al (1996) XTcf-3 transcription factor mediates beta-catenin-induced axis formation in Xenopus embryos. Cell 86:391–399. 10.1016/s0092-8674(00)80112-9

36. Velázquez-Miranda E, Díaz-Muñoz M, Vázquez-Cuevas FG (2019) Purinergic signaling in hepatic disease. Purinergic Signal 15:477–489. 10.1007/s11302-019-09680-3

37. Campos-Contreras ADR, Díaz-Muñoz M, Vázquez-Cuevas FG (2020) Purinergic signaling in the hallmarks of cancer. Cells 9:E1612. 10.3390/cells9071612

38. Vaupel P, Multhoff G (2021) Revisiting the Warburg effect: historical dogma versus current understanding. J Physiol 599:1745–1757. 10.1113/JP278810

39. Lehrich BM, Monga SP (2025) WNT-β-catenin signalling in hepatocellular carcinoma: from bench to clinical trials. Nat Rev Gastroenterol Hepatol. 10.1038/s41575-025-01127-y

40. Suzuki H, Mishra S, Paul S, Hoshida Y (2025) Molecular and immune landscape of hepatocellular carcinoma for therapeutic development. J Liver Cancer 25:9–18. 10.17998/jlc.2024.12.02

41. Rialdi A, Duffy M, Scopton AP, et al (2023) WNTinib is a multi-kinase inhibitor with specificity against β-catenin mutant hepatocellular carcinoma. Nat Cancer 4:1157–1175. 10.1038/s43018-023-00609-9

42. Rousset R, Mack JA, Wharton KA Jr, et al (2001) Naked cuticle targets dishevelled to antagonize Wnt signal transduction. Genes Dev 15:658–671. 10.1101/gad.869201

43. Wang D, Zhang S, Chen Y, et al (2018) Low expression of NKD2 is associated with enhanced cell proliferation and poor prognosis in human hepatocellular carcinoma. Hum Pathol 72:80–90. 10.1016/j.humpath.2017.09.016

44. Deldar Abad Paskeh M, Mirzaei S, Ashrafizadeh M, et al (2021) Wnt/β-catenin signaling as a driver of hepatocellular carcinoma progression: An emphasis on molecular pathways. J Hepatocell Carcinoma 8:1415–1444. 10.2147/JHC.S336858

45. Sanjai C, Hakkimane SS, Guru BR, Gaonkar SL (2024) A comprehensive review on anticancer evaluation techniques. Bioorg Chem 142:106973. 10.1016/j.bioorg.2023.106973

