## Supplementary_data for "The Adenosine Derivative IFC-305 Induces Transcriptomic Reprogramming and Attenuates Wnt/β-catenin Activity in HepG2 cells"

| **Region** | **Sequence** |
| --- | --- |
| *MAT2A* | Fw (5’-CTACGAGTAGAACGCTGTCCG-3’)  Rv (5’-CCAGTTTTAGCAACAGTTTCACA-3’) |
| *SENS3* | Fw (5’-CCGACATCCCGCCTTGAG-3’)  Rv (3’-TGTGTTTGCTTGGACAACTTCC-3’) |
| *GSTA1* | Fw (5’-GGGAGAGAACTATTGAGAGGAACA-3’)  Rv (5’-TTAAACGCTGTCACCGTCCT-3’) |
| *AKR1C2* | Fv (5’- GTCTGATGCGCTGCTCATTG-3’)  Rv (5’-CGAGAAGAACCATGGGTGGA-3’) |
| *ALDOB* | Fw (5’-TGTTCACACGGGTTCTTCTG-3’)  Rv (3’-CGGGCATTGGACCCTAGTA-3’) |
| *ALDOA* | Fw (5’-ATGAGTCCACTGGGAGCATT-3’)  Rv (5’-CTCAGACAGCCCATCCAACC-3’) |
| *LDHA* | Fw (5’-TGACGTCAGCATAGCTGTTCC-3’)  Rv (5’-AGTTCATCTGCCAAGTCCTTCA-3) |
| *SFRS4* | Fw (5’-GGCTACGGGAAGATCCTGGA-3’)  Rv (5’- TGCATCACGCAGATCATCAA-3’) |

**Supplementary Table S1.** List of primers

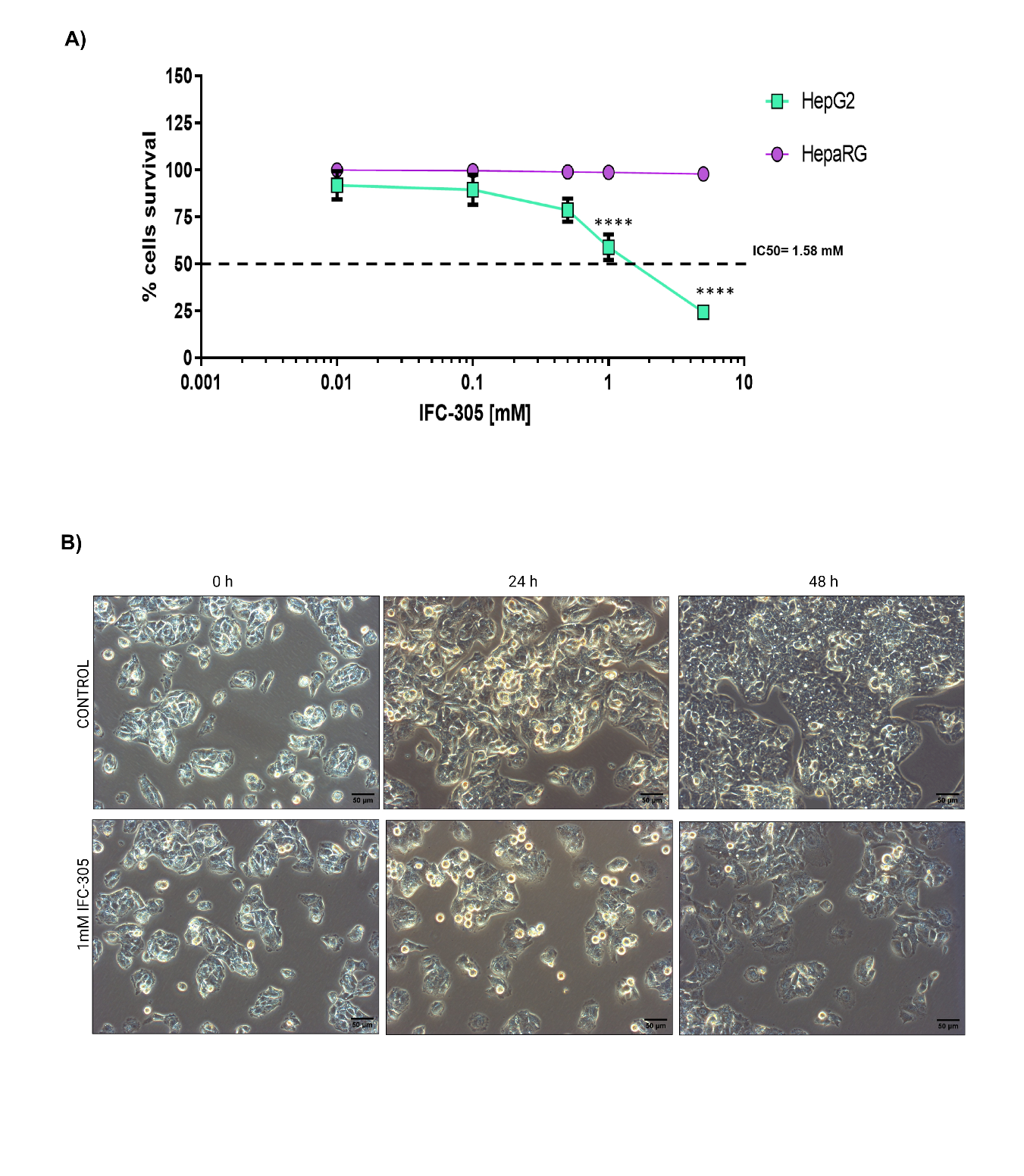

**Supplementary Figure 1. Cytotoxic effect of IFC-305 on HepG2 and differentiated HepaRG cells**. **A)** HepG2 and differential HepaRG cells were treated with increasing concentrations of IFC-305 (0.01–5 mM) for 48 h, and cell survival was evaluated by the sulforhodamine B (SRB) assay. IFC-305 significantly reduced cell survival in HepG2 cells at 0.5, 1, and 5 mM, whereas no significant concentration-dependent changes were observed in differentiated HepaRG cells. The dashed line represents 50% cell survival, and the calculated IC₅₀ for HepG2 cells was 1.58 mM. Data are presented as mean ± SEM (standard error of mean). ****p < 0.0001. **B)** Representative bright-field micrographs of HepG2 cells untreated (control) and exposure with 1mM IFC-305 at different incubation time (0, 24 and 48 hours). Image were acquired using Olympus XI7 microscope 20x. Scale bar = 50 μm.

**Supplementary Table S2.** List of 119 Differentially Expressed Genes (DEGs)

| **symbol** | **adjusted p-value <0.05** | **Log2FoldChange** |
| --- | --- | --- |
| ARG1 | 3.19E-10 | -2.71282252 |
| PNCK | 2.29E-06 | -2.48790824 |
| CA9 | 2.99E-05 | -2.14586232 |
| TNNI2 | 0.00626836 | -1.98358255 |
| MINAR1 | 5.48E-04 | -1.91099164 |
| MYO1G | 6.01E-15 | -1.82807157 |
| G6PC1 | 4.94E-22 | -1.80714709 |
| TNS1 | 2.15E-05 | -1.79699585 |
| EPO | 5.59E-07 | -1.75006519 |
| ATP2B2 | 6.01E-15 | -1.73218818 |
| RNF224 | 4.16E-04 | -1.71224006 |
| ALDH1L1-AS2 | 9.94E-07 | -1.71220514 |
| GSTA1 | 2.61E-06 | -1.68823111 |
| PFKFB3 | 0.02336856 | -1.61484796 |
| LINC02532 | 1.52E-08 | -1.60613456 |
| IGLON5 | 0.02487318 | -1.51680522 |
| SERPINA12 | 4.52E-15 | -1.48883391 |
| PNPLA7 | 8.85E-04 | -1.48725918 |
| FBLN5 | 3.87E-08 | -1.4725719 |
| IGF2 | 5.21E-18 | -1.47090304 |
| FBLN7 | 7.58E-04 | -1.46299862 |
| HAL | 2.82E-21 | -1.41996251 |
| CYP8B1 | 7.94E-05 | -1.40268486 |
| CLDN14 | 1.16E-11 | -1.39277435 |
| CYP7A1 | 2.49E-05 | -1.3766393 |
| TUBB1 | 8.35E-07 | -1.35221716 |
| LRRTM4 | 7.73E-06 | -1.3422919 |
| AMHR2 | 0.0029698 | -1.33462151 |
| AGXT | 5.03E-15 | -1.28461208 |
| SERPINA9 | 0.0021649 | -1.28112849 |
| NEURL1 | 0.0097686 | -1.27157231 |
| TNFSF10 | 7.51E-11 | -1.26862343 |
| HIF3A | 0.03509553 | -1.26354907 |
| SLC22A25 | 4.02E-04 | -1.262323 |
| SCN2A | 0.00327767 | -1.25822049 |
| ACSM2A | 5.05E-11 | -1.25229674 |
| LOX | 7.20E-04 | -1.23668437 |
| PCK1 | 4.52E-17 | -1.22702719 |
| SCTR | 0.01368212 | -1.21711579 |
| AKR1C2 | 4.01E-15 | -1.21664589 |
| GFI1B | 0.02336856 | -1.21307465 |
| SCARA3 | 1.46E-13 | -1.20760868 |
| HTR1D | 0.02204468 | -1.195335 |
| PLCG2 | 0.00302568 | -1.18893732 |
| APOL4 | 0.04244654 | -1.16521573 |
| C8G | 0.00628942 | -1.1614221 |
| HAVCR1 | 2.74E-06 | -1.15825388 |
| TRAIP | 1.78E-11 | -1.15511615 |
| EGLN3 | 2.13E-05 | -1.14002346 |
| HMGCS2 | 6.37E-09 | -1.13321627 |
| LINC01484 | 0.01052441 | -1.12409548 |
| SPCS2P4 | 0.03080246 | -1.12293675 |
| TNNT2 | 0.01657707 | -1.11911902 |
| GNMT | 7.63E-05 | -1.10796022 |
| NDRG1 | 8.76E-12 | -1.10749849 |
| INHA | 9.27E-05 | -1.10451787 |
| LGALS2 | 4.73E-14 | -1.08768686 |
| AGTR1 | 0.00395023 | -1.0836183 |
| HPD | 2.67E-12 | -1.08101445 |
| LACTBL1 | 6.44E-05 | -1.06171169 |
| UNC93A | 1.19E-06 | -1.06078176 |
| LCP1 | 3.89E-04 | -1.05362896 |
| ADGRD1 | 1.76E-04 | -1.03894603 |
| PPP1R3G | 1.19E-06 | -1.03476098 |
| SHBG | 1.90E-10 | -1.02504605 |
| GPD1 | 2.45E-09 | -1.02401987 |
| ADAM11 | 0.0122969 | -1.01685985 |
| AP1M2 | 0.00746477 | -1.00857236 |
| GGT6 | 0.01309153 | -1.00490248 |
| SLC17A2 | 6.01E-15 | -1.00181904 |
| SULF2 | 1.12E-14 | 1.01302901 |
| DOCK9 | 3.95E-04 | 1.01331793 |
| HBEGF | 0.00782603 | 1.01332622 |
| SGO2 | 0.00658962 | 1.01365379 |
| SOCS3 | 2.81E-05 | 1.05222464 |
| CRIP2 | 2.89E-05 | 1.05309751 |
| PCDH1 | 6.63E-07 | 1.06490293 |
| KLF5 | 0.0122337 | 1.0859427 |
| PALLD | 0.0013274 | 1.08917125 |
| MMP2 | 2.09E-05 | 1.09254512 |
| FOXC1 | 5.07E-06 | 1.0995636 |
| CHST6 | 0.02336856 | 1.10314015 |
| SERPING1 | 5.01E-05 | 1.10352372 |
| ODAM | 8.52E-10 | 1.10364521 |
| CEP55 | 0.00480674 | 1.10451009 |
| CD36 | 0.01810009 | 1.11712536 |
| PPIC | 0.00275136 | 1.12209852 |
| MAT2A | 4.59E-21 | 1.12878604 |
| SEMA3A | 0.0224055 | 1.13159438 |
| EFR3B | 0.01922394 | 1.13646857 |
| CDKN2B | 0.00113757 | 1.14007706 |
| TAGLN | 1.68E-10 | 1.14217636 |
| THBS2 | 0.00188392 | 1.19106866 |
| SESN3 | 3.79E-07 | 1.19590489 |
| DUSP5 | 3.79E-07 | 1.19652668 |
| PALD1 | 0.032629 | 1.24510048 |
| NKD2 | 0.00213461 | 1.25833345 |
| GPX8 | 0.04511766 | 1.26713125 |
| CYP4F2 | 8.19E-04 | 1.33625961 |
| PDGFA | 1.40E-09 | 1.34252281 |
| SOWAHB | 1.87E-06 | 1.36361929 |
| PLP1 | 0.01245906 | 1.37898133 |
| FLRT3 | 3.93E-13 | 1.42751662 |
| WNT11 | 0.00580387 | 1.45281126 |
| ITGA3 | 3.75E-07 | 1.47234919 |
| ANKRD1 | 1.26E-16 | 1.47823683 |
| KITLG | 1.01E-06 | 1.48052424 |
| GRAP2 | 0.04772071 | 1.48518791 |
| AGPAT2 | 4.48E-04 | 1.51971761 |
| NECTIN3-AS1 | 1.66E-10 | 1.52131703 |
| TNS4 | 0.03842685 | 1.59083857 |
| AGR2 | 0.00631912 | 1.6276883 |
| PLA2G2A | 0.01109736 | 1.62848385 |
| LINC00659 | 0.00101005 | 1.80593357 |
| WNT6 | 0.01052441 | 1.82142207 |
| ALPK1 | 1.41E-09 | 2.03480003 |
| CXCL8 | 0.00220347 | 2.03784204 |
| ERP27 | 0.00169317 | 2.16662626 |
| RNU2-1 | 6.11E-04 | 2.76515887 |

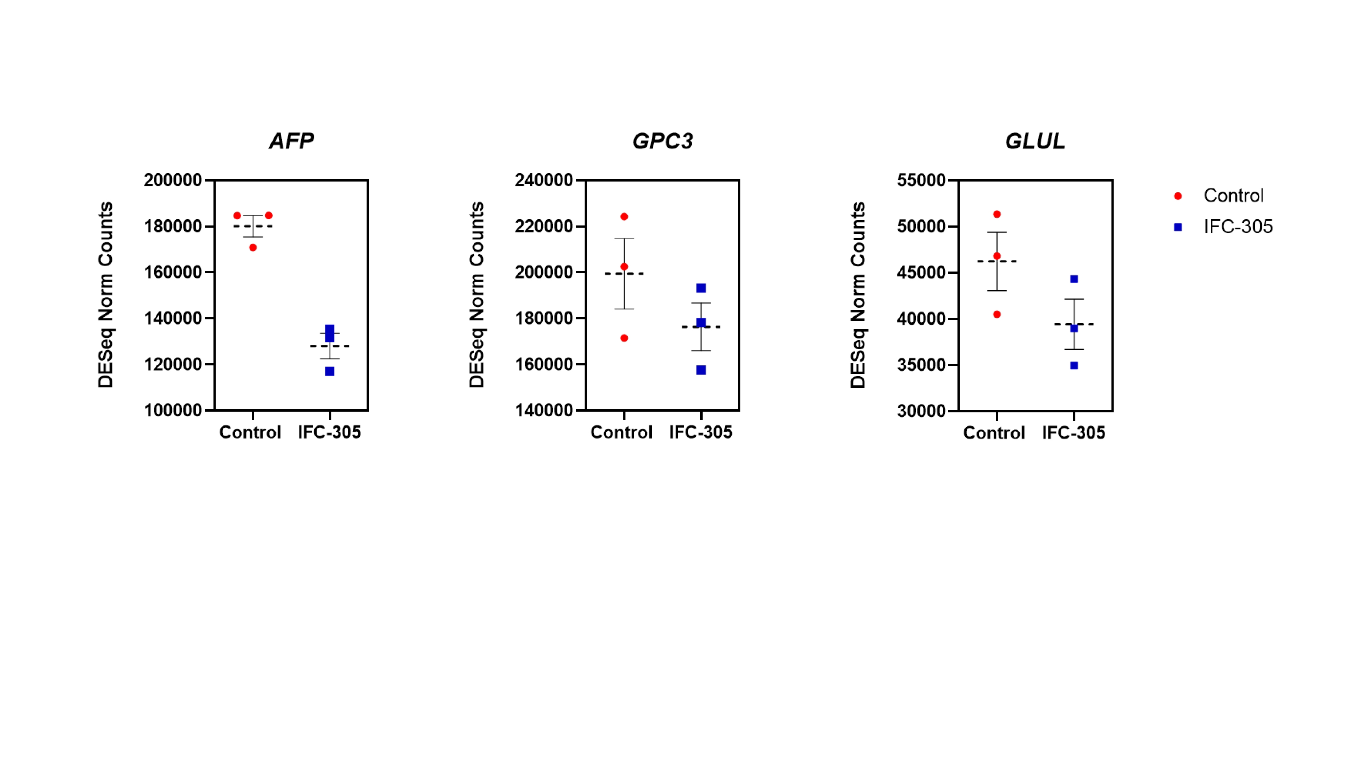

**Supplementary Figure 2. Expression of HCC phenotype-associated genes in HepG2 cells following IFC-305 treatment.** Dot plots showing DESeq2 normalized expression counts of hepatocellular carcinoma markers; *AFP, GPC3* and *GLUL* obtained from the RNA-seq in untreated cells (control) and IFC-305 treated cells. Data represent individual value plots with the standard error of the mean (SEM).

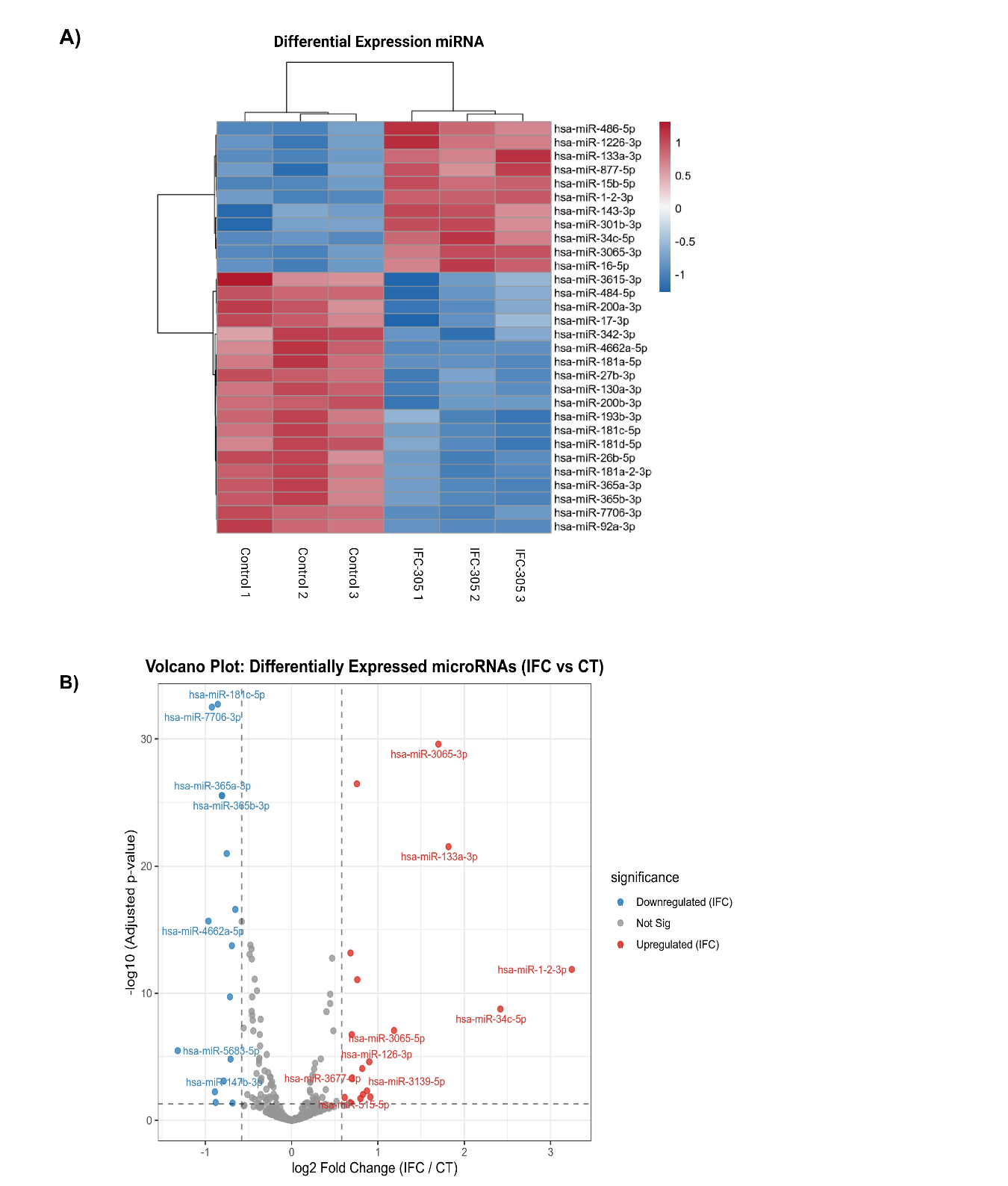

**Supplementary Figure 3. IFC-305 alters the miRNA expression profile in HepG2 cells.** A) Heatmap showing differentially expressed miRNA following IFC-305 treatment compared with untreated control.  A total of  33 DEMs were identified; 18 upregulated and 15 downregulated B) Volcano plot showing significantly upregulated and downregulated miRNAs are indicated in red and blue, respectively, whereas non-significant miRNAs are shown in gray. Differential expression was defined as adjusted p-value <0.05 and log2 FC ≥0.58.
